# Behavioral and Neural Mechanisms of Essential Oil–Mediated Spatial Repellency in *Anopheles* Mosquitoes

**DOI:** 10.64898/2026.12.29.777379

**Authors:** Minh N. Nguyen, Cole J. Meier, Hailey A. Luker, Christopher J. Potter

## Abstract

Malaria cases have risen since 2022, coinciding with the continued spread of insecticide resistance in *Anopheles* populations. Because indoor residual spraying and insecticide-treated nets both depend on insecticides that kill mosquitoes on contact, this resistance directly threatens their effectiveness. Tools that keep mosquitoes away from people without needing to kill them could complement these methods. One approach is the use of spatial repellents that deter mosquitoes at a distance by disrupting olfactory-guided host seeking. However, current spatial repellent products often rely on volatile pyrethroids, which are also insecticidal and may therefore contribute to selection for resistance. Plant-derived essential oils are a chemically diverse source of potentially volatile repellents, but how they act on the olfactory system of *Anopheles* mosquitoes remains poorly understood. Here, we evaluated 20 plant-based essential oils as candidate spatial repellents against *Anopheles gambiae* using three odor-based behavioral assays. In the hand-in-cage assay, all oils except one reduced mosquito landings significantly in the presence of human host cues, indicating that they can function well as repellents without direct contact. In the close-proximity response assay, strong repellents such as lemongrass, peppermint and spearmint triggered avoidance responses from mosquitoes within 30 seconds, whereas weak repellents such as amyris, cedar and patchouli did not evoke responses significantly different from the solvent control. In the tube assay, some oils, including geranium, white camphor, clove, amyris, cedar and patchouli, were not potent enough to keep mosquitoes away from the treated half of the tube. The results from the three assays suggest that although the oils can reduce attraction to the host when applied close to the skin, not all of them spatially repel mosquitoes. Calcium imaging of antennal odorant receptor neurons shows a different activation pattern between spatial repellent oils and non-spatial repellent oils. Chemical composition analysis indicated that the most effective oils were enriched in smaller, more volatile monoterpenes and monoterpenoids. Based on this analysis, we applied several criteria to select candidate active ingredients from the tested oils, then used the abundance and repellency weights of these candidates to predict the repellency of untested oils. These predictions matched well with the observed repellency in the close-proximity assay. Together, these results support the feasibility of developing plant-derived spatial repellents that act through olfactory mechanisms and provide a framework for identifying the active compounds and neuronal targets that drive mosquito avoidance.

## Introduction

Malaria remains a major global health burden, and recent increases in malaria cases highlight the need for additional vector control strategies.^1,2^ Vector control relies heavily on insecticide-treated nets (ITNs) and indoor residual spraying (IRS) and the combined use of these interventions has historically reduced malaria case numbers; however, recently, the efficacy of these tools have stalled^3,4^. Many factors contribute to this trend, including the widespread and sustained use of ITNs and IRS which has selected for pyrethroid resistance.^5–7^ Additional interventions that reduce human-mosquito contact without relying on insecticides could complement existing approaches and help curb the rise of insecticide resistance.^8–10^

Spatial repellent products added to ITNs could provide additional protection, reduce mosquito exposure to insecticides, and further reduce malaria transmission. Spatial repellents are volatile chemicals that act at a distance to deter mosquitoes from a treated area.^11–15^ Spatial repellents disrupt host-seeking, before human-mosquito contact even occurs, unlike topical contact repellents which prevent biting after a mosquito lands on a host.^16–20^ Therefore, spatial repellents can be an efficient tool for reducing human-mosquito exposure near homes, entryways, outdoor gathering spaces, or other settings where insecticide-treated nets are not present. Recent studies using volatile pyrethroid spatial repellents have shown that spatial repellency can reduce malaria transmission when added to existing vector control tools.^8,13,21^ However, extensive and continued use of these volatile pyrethroid spatial repellents may impose selective pressure on mosquito populations to further develop insecticide resistance.^22–24^

Spatial repellents that act on a different target could provide protection without adding to this pressure. Transfluthrin appears to repel mosquitoes primarily by activating voltage-gated sodium channels, the same target through which pyrethroids kill, and these activities could possibly synergize with repellent odor activation of olfactory neurons.^25,26^ Identifying odors that repel mosquitoes through olfactory mechanisms would therefore greatly expand our repertoire of spatial repellents. Plant-derived essential oils are promising candidates because they contain complex mixtures of volatile compounds that interact with insects. Essential oils have long been used and reported to reduce mosquito attraction or biting.^27–33^ However, their mechanisms of action are often unclear.

Understanding the mechanism is crucial for two reasons. First, knowing the exact biological targets of these oils could help design repellent blends that act on several targets at once, thus making it harder for mosquitoes to evolve resistance. Second, knowing whether an essential oil acts as a contact repellent or odor repellent or through another mechanism, such as masking human odor, could guide how it should be used. An odor that repels mosquitoes on its own could protect an area when emitted from a dispenser, without needing to be applied to skin and reapplied every few hours. Meanwhile, an oil that works only on contact or by masking human odor must be applied to skin to prevent biting. Misclassifying an oil’s mode could therefore lead to its use in settings where it could prove ineffective.

Many studies rely solely on assays that measure landing or biting after topical application^34,35^ making it difficult to distinguish spatial repellency from contact repellency, reduced attraction, or host odor masking.^36,37^ As a result, effective spatially repellent essential oils may be overlooked. To have a more complete view of how essential oils influence mosquito behavior and to isolate different aspects of odor-mediated repellency, we used three complementary odor-based behavioral assays: (i) the hand-in-cage assay, which is similar to the widely used arm-in-cage assay but prevents direct contact between mosquitoes and the repellent, (ii) the close-proximity response assay to measure the immediate response of individual mosquitoes to an odor source and have a rapid readout of short-range olfactory repellency^38,39^, and (iii) the tube assay measures group-level spatial avoidance over a longer time scale in a confined arena, allowing odorants to accumulate and revealing repellency that may emerge over time.^10,38^

We selected 20 essential oils based on previous reports of mosquito repellency,^28,29,31,32^ which had either (i) not been assessed for their spatial repellency specifically, or (ii) had been demonstrated as a promising repellent against a non-*Anopheline* mosquito. Most oils exhibited repellency across the three behavioral assays, although repellency varied by assay, suggesting that different odor-based tests captured distinct components of repellent activity. Oils that were consistently effective activated overlapping antennal olfactory neuron responses, supporting a shared odor-mediated basis for spatial repellency. Chemical profiling further showed that the most active oils were enriched for small monoterpene and monoterpenoid compounds, despite sharing few specific constituents. By integrating chemical composition with behavioral responses, we were also able to predict the repellency of previously untested oils, and these predictions correlated with subsequent experimental measurements. Together, these results identify promising plant-based spatial repellent candidates and provide a framework for predicting and prioritizing untested essential oils.

## Results

### Essential oils reduce mosquito landings in the presence of human host cues

We selected 20 essential oils to test for spatial repellency against *Anopheles gambiae*. These essential oils were selected as each demonstrated promise as a mosquito repellent but had either (i) not been assessed for spatial repellency, or (ii) had been demonstrated to repel other genera of mosquitoes but not tested with *Anopheles* mosquitoes^27–29,31,32^. The following essential oils were evaluated: amyris, basil, cedar, chamomile, cinnamon, citronella, clove, catnip, geranium, lavender, lemon eucalyptus, lemongrass, litsea, palmarosa, patchouli, peppermint, rosemary, spearmint, thyme, and white camphor. Because most of the selected oils have been tested only in arm-in-cage assays, where mosquitoes can touch the treated skin, we first evaluated them for spatial repellency using a hand-in-cage (HIC) assay, which prevents contact between the oil and the mosquitoes’ legs (**Figure 1A**). In this assay, a reduction in mosquito landings indicates spatial repellency. All treatments tested, except for chamomile essential oil, significantly reduced mosquito landings compared to the solvent control (p < 0.01, one-sided one-sample t-test against mean of 0; **Figure 1B**). In particular, seven oils – catnip, lemongrass, clove, cinnamon, spearmint, thyme and litsea – completely reduced mosquito landings (100% reduction), while the other 13 oils reduced landings by 70–99%. These results suggest that all oils except chamomile can reduce mosquito attraction to a human host without direct contact. However, this assay alone cannot determine whether the reduction in landings is caused by odor spatial repellency or by other mechanisms, such as masking host odors or confusing host-seeking mosquitoes. We therefore tested these oils in assays designed specifically to measure spatial repellency directly.

**Figure 1.**
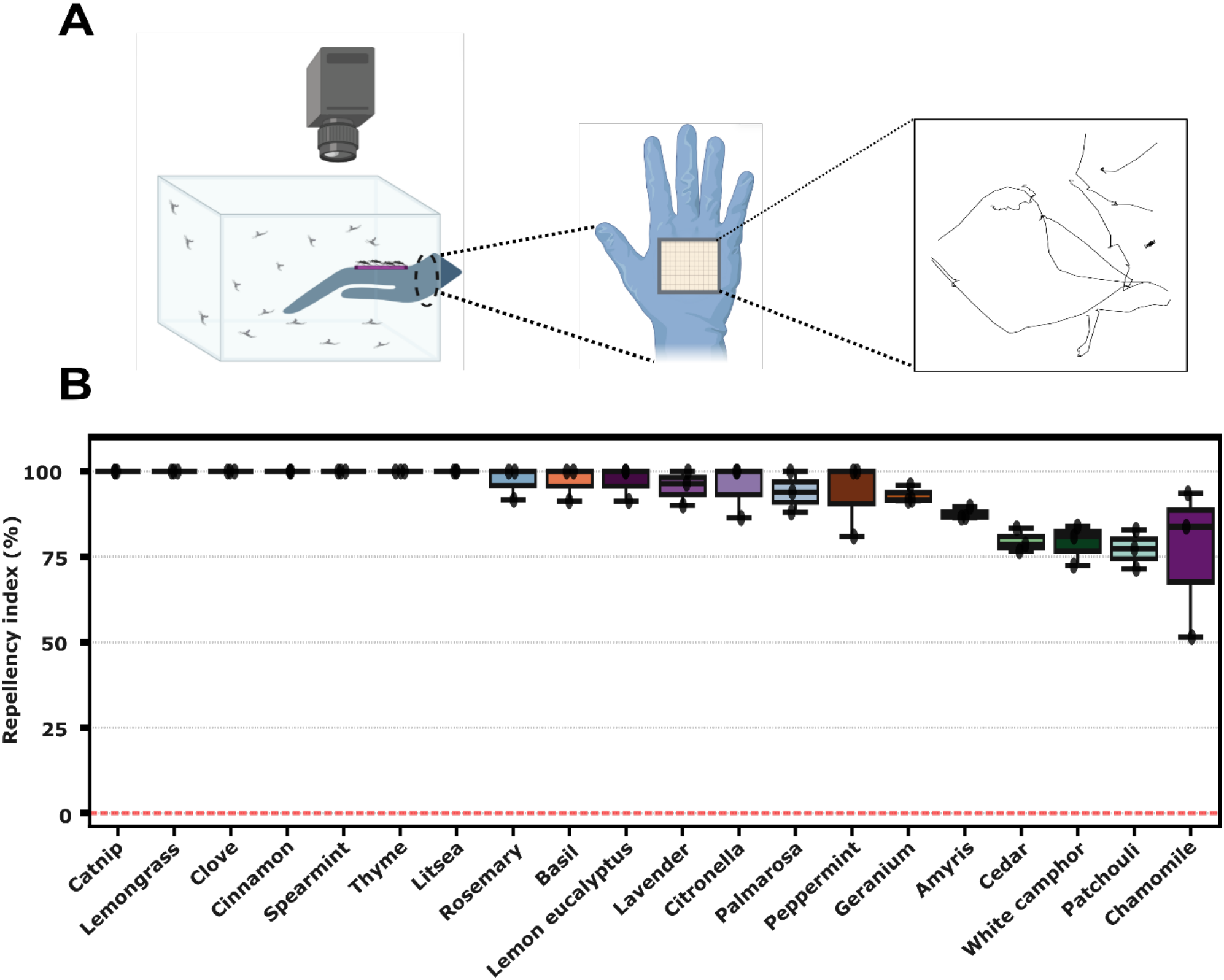
Essential oils reduce mosquito landings in the presence of human host cues. (**A**) Schematic of the hand-in-cage assay, where a gloved human hand was placed behind a netted window that allowed host cues to pass through but prevented mosquitoes from contacting treated skin. Essential oils were mixed into acetone at 10% v/v and applied to the netting above the hand. Representative image showing trajectories of mosquitoes landing within 5 seconds. (**B**) Repellency indices of 20 oils. For all oils except chamomile, p < 0.01, one-sided t-test to mean of 0 (n=3).

### Repellent efficacy of different essential oils in the close proximity response assay

To evaluate immediate spatial repellency in the absence of human odors, we used the close proximity response assay (CPA), which measures rapid odor-mediated avoidance (**Figure 2A**). Out of the 20 essential oils, 11 repelled 100% of mosquitoes within 30 seconds; these included lemongrass, peppermint, geranium, basil, catnip, litsea, lemon eucalyptus, chamomile, lavender, citronella, and cinnamon (**Figure 2B**). Spearmint, white camphor, palmarosa, rosemary and thyme repelled 86.3%–96.7% of mosquitoes within 30 seconds. Clove repelled 57.7% and the remaining oils repelled only 3.3%–16.7% of mosquitoes within 30 seconds. All the essential oils tested, except for amyris, cedar and patchouli, significantly repelled mosquitoes compared to the solvent control (Log-rank test, Bonferroni corrected p < 0.05). However, each treatment varied in its repel times (Fligner-Killeen test, p < 0.001). In particular, thyme, palmarosa and clove produced the most variable repel times, each differing significantly from 13–14 of the other oils (pairwise Fligner–Killeen tests, Holm-corrected p < 0.05; **Figure 2C**). In contrast, oils with short and consistent repel times were more likely to provide dependable protection. When comparing the oils’ performance in the CPA to the HIC assay, we observed a poor correlation between the two (Spearman’s ρ = 0.32, p = 0.16) (**Figure 2D**). Some oils, such as cedar and amyris, have high repellency indices in HIC but low repellency indices in CPA. This suggests that the two assays measure different aspects of repellency: although the HIC assay excludes contact repellency, it may still involve mechanisms other than the spatial odor repellency measured in the CPA.

**Figure 2.**
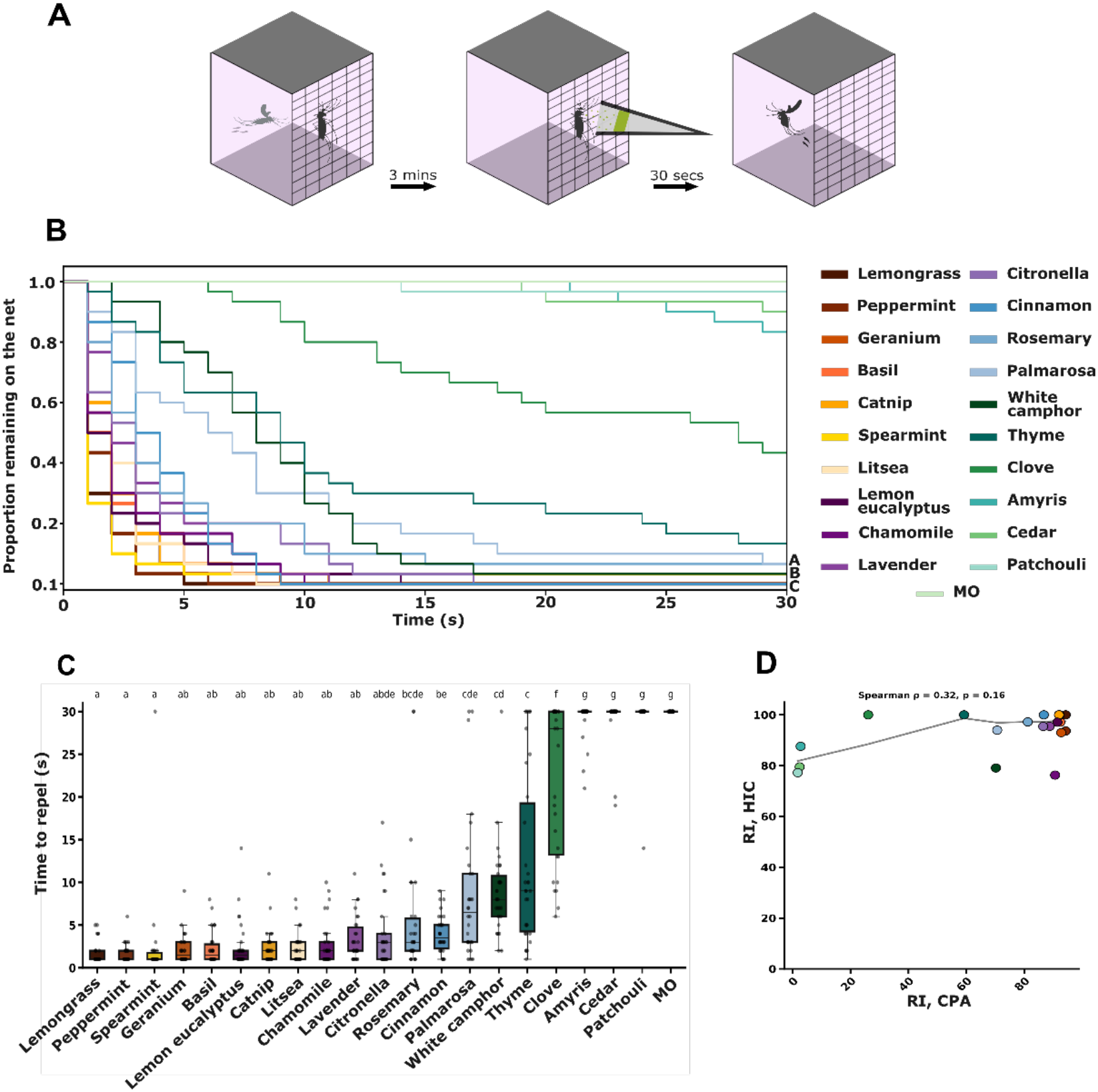
The close-proximity response assay. **(A)** Schematic of the close-proximity response assay. Reproduced from Nguyen et al. 2025^39^. The time to mosquito flight from a treatment was recorded for up to 30 seconds. All oils were diluted in mineral oil at 10% v/v, n = 30 animals (**B**) Kaplan–Meier survival curves showing the proportion of mosquitoes remaining on the mesh over time for each oil. Overlapping oils are indicated by letters on the right side of the graph as follows: A - rosemary, palmarosa, B - spearmint, white camphor, C - lemongrass, peppermint, geranium, basil, catnip, litsea, lemon eucalyptus, chamomile, lavender, citronella, cinnamon. (**C**) Time to mosquito flight from each treatment in seconds. Pairwise log-rank tests with Holm correction were performed to determine significant differences between the oils. Groups that do not share the same letter are significantly different from each other (p < 0.05). **(D)** Mean repellency index of each treatment in the HIC and CPA. Grey line, lowess curve as a visual guide only, Spearman ρ = 0.32, p = 0.16.

### Repellent efficacy of different essential oils in tube assay

To evaluate spatial repellency of a treatment over a long duration, we used the tube assay (**Figure 3A**). Here, 14 out of 20 essential oils showed a significant effect compared to the solvent control after 30 minutes (Mann–Whitney U test, p < 0.05, **Figure 3B, Figure S1**). The remaining six oils (white camphor, patchouli, geranium, cedar, clove, amyris) did not differ significantly from the solvent control (**Figure 3B**). Of these, patchouli, cedar and amyris were consistently non-repellent in both the CPA and the tube assay, whereas geranium, white camphor and clove had significant effects in the CPA, suggesting that, at least at the concentration tested, they might act at short range but not over long distance. When comparing these oils’ performance in the tube assay to the CPA, we observed a moderate correlation between repellency as measured in the tube assay and in the CPA (Spearman ρ = 0.59, p = 0.0058, **Figure 3C**). This indicates that the two assays capture similar aspects of repellency. In contrast, repellency measured in the tube assay had a weak and non-significant correlation with that in the HIC (Spearman ρ = 0.40, p = 0.084, **Figure 3D, Figure S2**). This suggests that the HIC measures aspects of repellency beyond spatial odor repellency, which is measured in both the CPA and the tube assay. As we aimed to focus on the direct spatial odor repellency of the essential oils, we used the CPA and tube assay for subsequent analyses and experiments.

**Figure 3.**
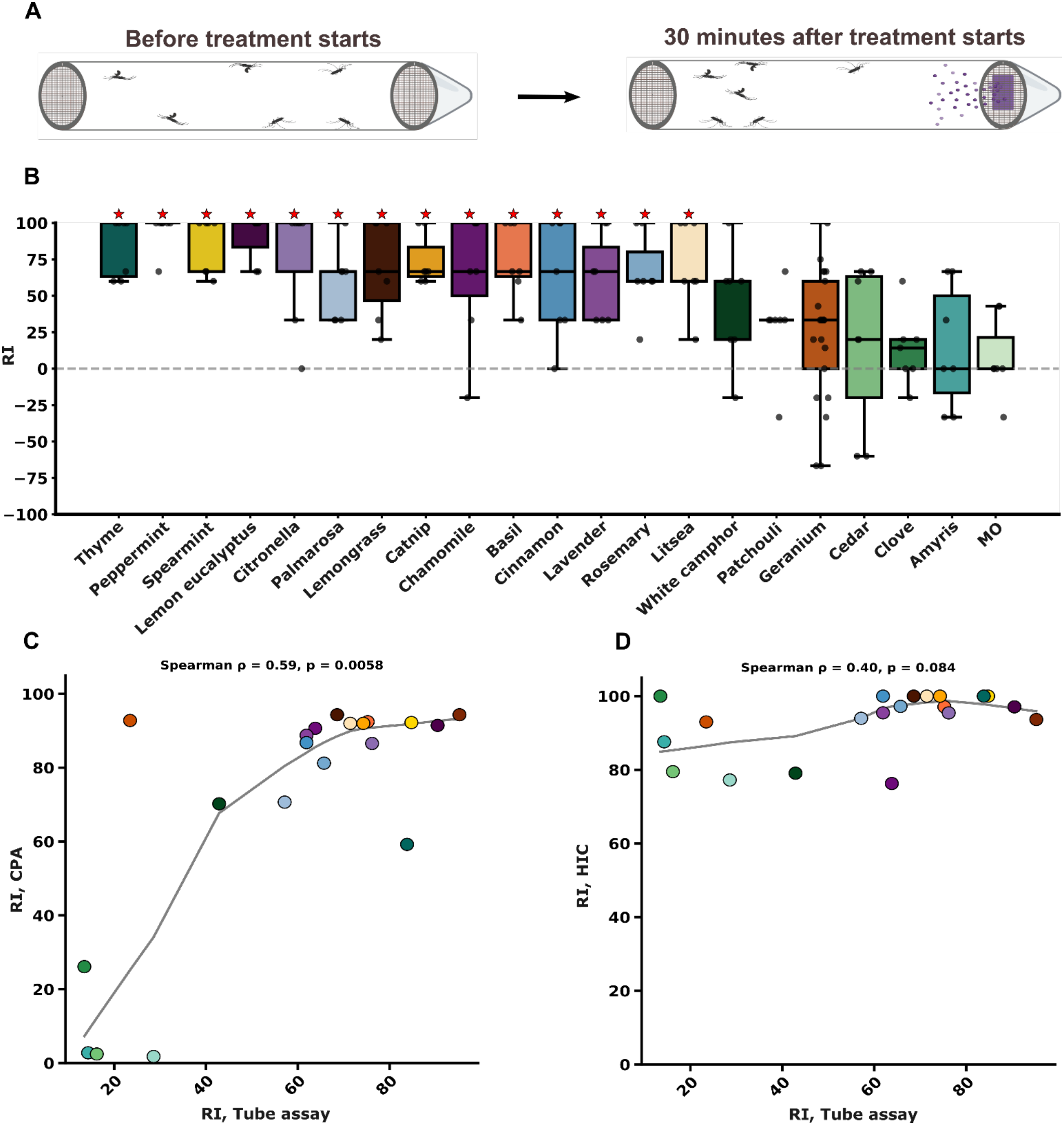
Tube assay. **(A)** Schematic of tube assay. 6–8 mosquitoes were allowed to acclimate inside the test tube before treatment starts. The distribution of mosquitoes was observed for 30 minutes. All oils were diluted in mineral oil at 1% v/v. **(B)** Repellency indices of 20 tested oils and solvent oil at 30 minutes. Stars indicate significant difference from solvent control (Mann–Whitney U test, p < 0.05) (n = 7 trials for all odors except for geranium, n = 21 trials). **(C)** Correlation plot between RI in CPA and tube assay. **(D)** Correlation plot between RI in HIC and tube assay. Grey lines, lowess curves for visual guide only.

### Potent essential oils evoke strong responses from antennal odorant receptor neurons

Having identified essential oils that function as spatial repellents in behavioral assays, we next asked whether these oils activate shared antennal olfactory receptor neurons. Using transgenic *An. gambiae* expressing the calcium sensitive reporter GCaMP6s in Orco-expressing neurons, we monitored the activity of olfactory receptor neurons to all 20 essential oils (**Figure 4A**, **Figure 4B, Figure S3**).

**Figure 4.**
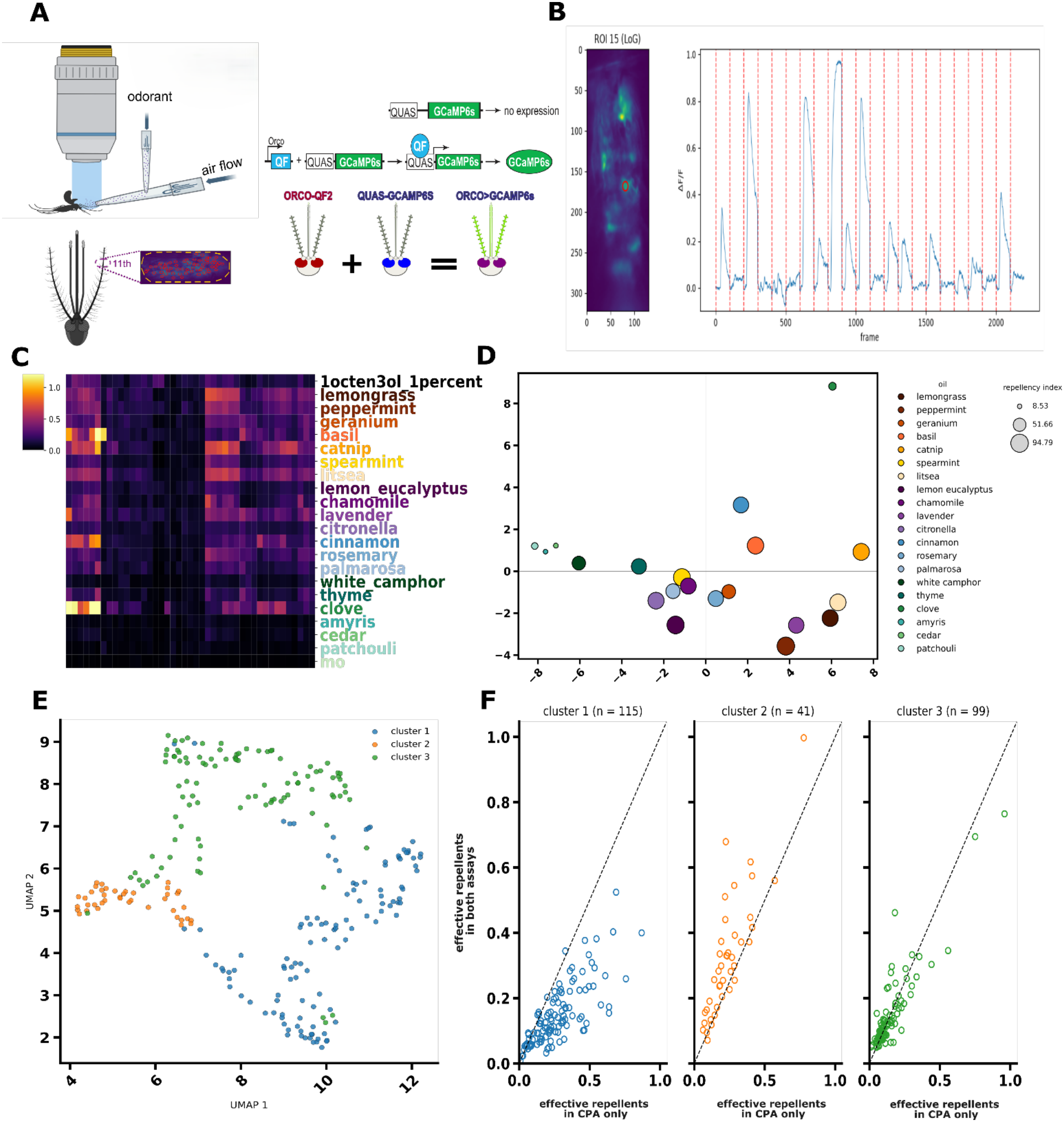
Essential oil repellency is associated with antennal olfactory neuron activity. (**A**) Schematic of calcium imaging from the 11th antennal segment of transgenic *Anopheles* mosquitoes expressing GCaMP6s in Orco-positive olfactory receptor neurons. **(B)** Responses of one ROI in one example animal to 20 odors and 2 control odors (n = 6 animals in total). (**C)** Activation pattern from one animal’s antennal neurons to 20 essential oils, 1-octen-3-ol, and solvent control. Rows indicate odor stimuli and columns indicate regions of interest corresponding to responding neurons. Color indicates peak ΔF/F response amplitude. (**D**) Principal component analysis of population-level antennal responses showing separation among odors based on olfactory activation patterns. **(E)** Uniform Manifold Approximation and Projection (UMAP) graph showing three clusters of cells from all animals. **(F)** Neuronal responses of each cluster from (E) to oils that were effective in both assays or in the CPA assay only.

Seventeen of the 20 oils activated a broad population of antennal neurons, with substantial overlap between oils (**Figure 4C**). About half of the oil pairs (96 of 190) activated overlapping sets of neurons more than expected by chance (one-sided Fisher’s exact test, p < 0.05 in ≥ 3 of 6 animals), sharing on average 30–80% of their combined responsive neurons (mean Jaccard index, 0.3–0.8) (**Figure S4**). The remaining three oils (amyris, cedar and patchouli), which were also the least repellent in both the CPA and tube assays, activated very few neurons in every animal (1.0–4.7% of neurons vs 40–70% for the other oils). The same pattern was apparent in a principal component analysis: these three oils grouped together at the low end of PC1, which closely tracked activation strength (Spearman ρ = 0.84–0.98, p < 10⁻⁵ in each animal; **Figure 4D**). Thus, oils that failed to activate antennal neurons also failed to repel mosquitoes in spatial repellency assays.

Among the 17 oils that did activate neurons, however, the level of activation did not predict repellency: neither the proportion of activated neurons nor the mean response amplitude correlated with the repellency index (Spearman p > 0.1 in each of 6 animals). We therefore asked whether repellency is reflected in which neurons respond rather than how many. Pooling responsive neurons across animals and grouping them by their odor-response profiles (Ward’s hierarchical clustering, k = 3; visualized by UMAP, **Figure 4E, Figure S5**) revealed two populations that distinguished the 14 oils effective in both assays from the 3 oils repellent in the CPA only: cluster 2 neurons responded more strongly to the effective oils in both assays (0.32 vs 0.24 ΔF/F, Wilcoxon signed-rank p < 0.001), whereas cluster 1 neurons responded more strongly to the CPA-only oils (0.15 vs 0.27 ΔF/F; Wilcoxon signed-rank p < 0.001); cluster 3 showed no difference (p = 0.67) **(Figure 4F**).

### Potent essential oils are enriched for monoterpenes and monoterpenoids

Essential oils are predominantly comprised of terpenoids which are a diverse class of botanical metabolites^40^. The precise quantity and identity of the terpenoids found in each of the essential oils tested here is described in the manufacturer-provided GC-MS data. Using this, we investigated whether essential oil repellency could be described by the molecular profile of the composite ingredients. We grouped terpenoids by three major chemical features: (i) whether they contain an oxygenated functional group (terpenoids), or strictly consist of hydrocarbons (terpenes), (ii) the number of isoprene units found in the base skeleton of the molecule (monoterpenes/monoterpenoids—C10, sesquiterpenes/sesquiterpenoids—C15, etc.), and (iii) whether there are ring structures present in the molecule (acyclic, monocyclic, bicyclic, etc.). Using these molecular features, the sub-class of any terpenoid can be described. It is important to note, however, that the term ‘terpenoid’ can be used generally for the entire class of molecules. Using an aggregated measure of repellency for each essential oil across all 3 behavioral assays, we examined whether repellency was correlated with terpenoid ingredients, as described by their general molecular features.

Essential oils consisting of an abundance of terpenes appeared to be marginally less repellent than oils with a greater abundance of oxygenated terpenoids though neither of these molecular sub-features strongly correlated with repellency (**Figure 5A**; Terpene R^2^ = 0.08533; Terpenoid R^2^ = 0.1027). Much more predictive of repellency was the relative abundance of monoterpenes/monoterpenoids and sesquiterpenes/sesquiterpenoids. Essential oils with an abundance of monoterpenes/monoterpenoids were positively correlated with more repellent oils (Mono- R^2^ = 0.5676), whereas a greater abundance of sesquiterpenes/sesquiterpenoids was negatively correlated with repellency (Sesqui- R^2^ = 0.6295). Diterpenoids (C20) or larger were not meaningfully abundant in the GC-MS data for any of the oils (**Figure 5B**). The relative abundance of terpenoids with various carbocyclic structures appeared to be more strongly correlated with repellency for oils when in excess (**Figure 5C**); for example, essential oils highly abundant in acyclic and monocyclic terpenoids appeared to be positively correlated with repellency (Acyclic R^2^ = 0.1718; Monocyclic R^2^ = 0.1210), whereas the presence of bicyclic terpenoids was not correlated with repellency (Bicyclic R^2^ = 0.01411), and tricyclic terpenoids were negatively correlated with repellency (Tricyclic R^2^ = 0.3987). Altogether, this demonstrates that different elements of the molecular composition of the terpenoids within an essential oil can loosely predict the repellency of an essential oil. This is likely due to the physiochemical differences between these molecular classifications, which play an important role in driving spatial repellency against the mosquito. For example, smaller, more volatile odorants, such as the monoterpenes and monoterpenoids, have a higher chance of reaching the antennae of the mosquito at meaningful airborne concentrations than lower volatility odorants. These physiochemical properties are particularly important to consider when predicting the repellency of an essential oil, or its ingredients, since they impact the measured repellency independent of odorant receptor interactions.

**Figure 5.**
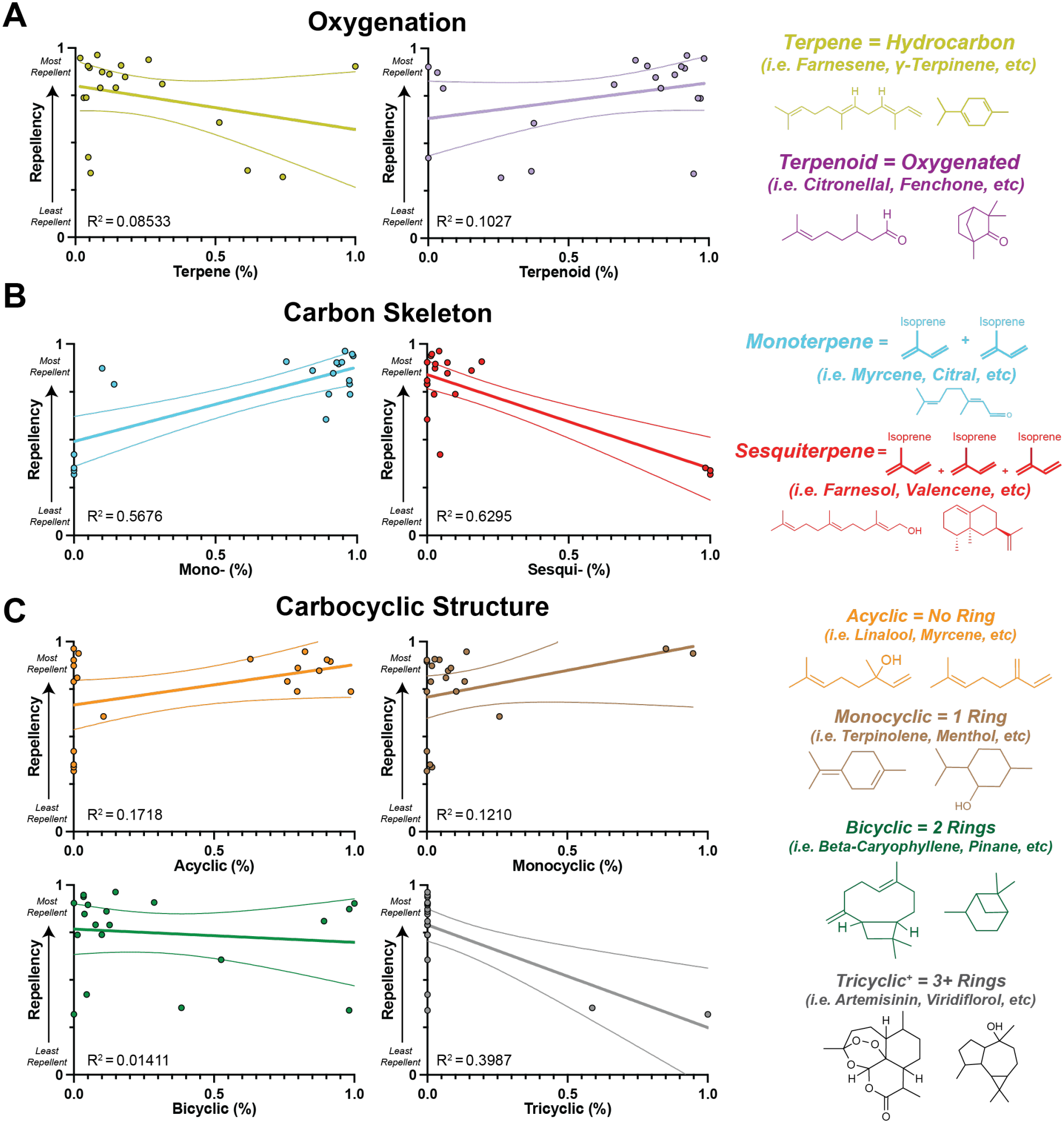
Correlation plots of terpenoid sub-classes and aggregated repellency indices. Relative abundance of major chemical classes in each essential oil based on manufacturer-provided GC-MS data, plotted against the aggregated repellency index calculated from a combination of the average response of the close-proximity assay, the tube-assay, and the hand-in-cage assay for each oil. (**A**) Correlation plots of the oxygenation status of the terpenoids in each oil. Terpene—a pure hydrocarbon molecule; Terpenoid—a hydrocarbon skeleton containing an oxygenated functional group. (**B**) Correlation plots of the carbon skeleton size of the terpenoids in each oil. Monoterpenes/Monoterpenoids—a carbon skeleton consisting of 2 isoprene units (or 10 base carbon atoms); Sesquiterpenoid—a carbon skeleton consisting of 3 isoprene units (or 15 base carbon atoms). (**C**) Correlation plots of the carbocyclic structure of the terpenoids in each oil. Acyclic—no ring structures present; monocyclic—a single ring structure present; Bicyclic—2 ring structures present; Tricyclic—3 ring structures present. Schematic examples of each molecular feature are shown on the right of each sub-panel.

### Predicting repellency of untested oils based on their ingredients

Having characterized the relationship between the terpenoid composition of an essential oil and its repellency, we next used this composition to predict the repellency of new, untested essential oils (**Figure 6A**). For each untested oil, we classified its constituent compounds into the terpenoid subclasses shown in **Figure 5**. We then computed the cosine similarity in terpenoid composition between each untested oil and each tested oil, and calculated the predicted repellency index of an untested oil as the sum of its similarities to the tested oils **(Figure 6B**), weighted by their repellency. One caveat of this method is that oils with compositions similar to those of potent oils will score higher, while oils whose constituents are absent from the tested oils will score lower, regardless of their actual repellency. It is important to note that we are not considering potential synergistic interactions amongst the compounds. Nevertheless, this method could potentially reduce the number of oils that would need to be screened experimentally: essential oils with a composition that resembles those of the tested oils would be predicted to repel similarly, so future screening could focus on oils with distinct chemical compositions.

**Figure 6.**
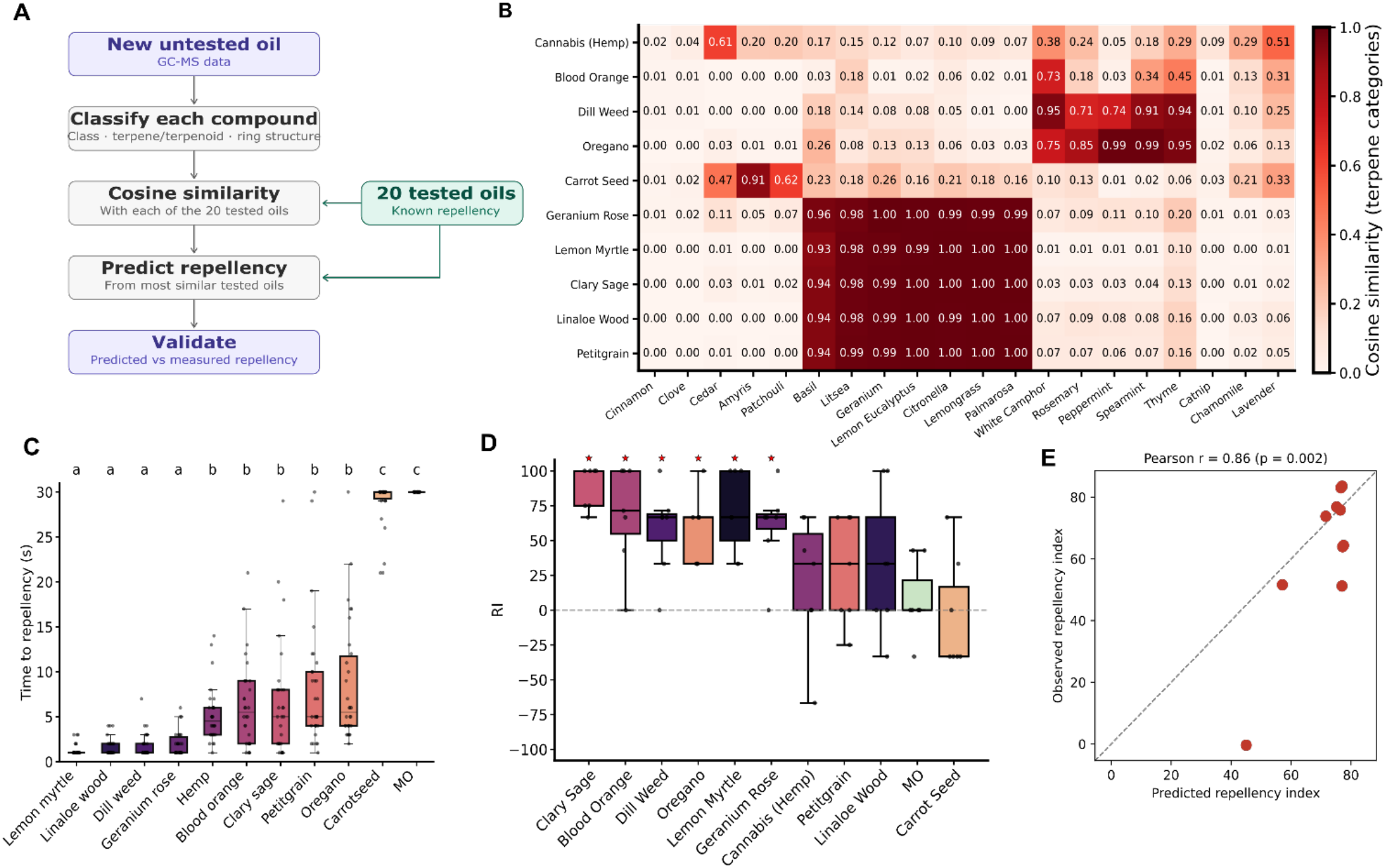
Predicting and testing repellency of ten commercial essential oils. **(A)** Process to predict repellency of untested oils, based on their chemical composition similarity to tested oils. **(B)** Cosine similarity between 10 untested oils and 20 tested oils, using molecular profile of the composite ingredients. **(C)** Close proximity assay behavioral results of the 10 essential oils (n=30 animals). **(D)** Tube assay repellency indices (RI) for the ten essential oils. Red asterisks indicate RI values at 30 minutes significantly different from solvent control (p < 0.05). Statistical analysis was performed using Wilcoxon signed-rank test, n = 7 trials per odor, with 6–8 mosquitoes per trial. **(E)** Correlation plot between observed repellency indices and predicted repellency indices of 10 essential oils.

To test this approach, we selected 10 essential oils that shared similar terpenoid category profiles with oils in the tested panel (maximum cosine similarity per oil 0.61–1.00, **Figure 6B**) but that were not similar to one another in individual compounds (pairwise cosine similarity 0–0.61, the highest being between clary sage and petitgrain, **Figure S6**). Based on their similarities to the tested oils, we predicted that cannabis (hemp) and carrot seed, which resemble oils with low repellency indices in the CPA and tube assays, would be the least repellent, whereas the remaining eight oils would show mid to high repellency, with predicted mean repellency indices of approximately 72–78% (**Figure S2**). Our CPA experiments indicated that all oils except carrot seed showed significant repellency compared to solvent control (log-rank test with Holm correction, p < 0.05, **Figure 6C**). In the tube assay, cannabis (hemp), petitgrain, linaloe wood and carrot seed did not have a significant difference from the solvent control at 30 minutes, while other oils did (Mann–Whitney U, p < 0.05, **Figure 6D**). Overall, our predicted repellency indices correlated well with our mean observed repellency indices across the two assays (Pearson r² = 0.74, p = 0.002), suggesting that for future screening, composition similarity can be used to narrow down oils with distinct chemical compositions that need to be tested experimentally.

## Discussion

Plant-derived essential oils have long been used as insect repellents, but the mechanisms through which they deter mosquitoes remain poorly understood. Here, we used complementary behavioral assays and antennal calcium imaging to evaluate 20 essential oils as spatial repellents against *Anopheles* mosquitoes. We found that essential oils differ substantially in both potency and behavioral context. Some oils, including lemongrass, peppermint, geranium, basil, catnip, spearmint, and litsea, elicited rapid and consistent avoidance in the close-proximity response assay. Others, such as peppermint and lemon eucalyptus, performed especially well in the tube assay, indicating strong repellency over longer time scales. Most oils also reduced landings in the presence of human host cues, suggesting that essential oils can interfere with host seeking even when attraction cues are present.

The three behavioral assays used here reveal distinct features of odor-mediated repellency. The hand-in-cage assay tests whether odors reduce mosquito landings in the presence of human cues. However, reduced landings in this assay may arise from several mechanisms, including active spatial repellency, reduced attraction, masking of host odorants, or disruption of the host odor blend^10^. The close-proximity response assay measures the rapid response of individual mosquitoes to an odor source in the absence of host cues^38,39^. Since this assay does not allow direct contact with the odor source, it is well suited for identifying fast-acting spatial repellents. The tube assay measures group-level avoidance over longer time scales and allows odorants to accumulate in a confined space^38^. This can reveal repellents that require higher airborne concentrations or longer exposure times to become effective. Thus, no single assay fully defines the repellent mode of action. Instead, the combined results provide a more complete view of how each essential oil influences mosquito behavior^38^.

The differences between assays were informative. Geranium was highly effective in the close-proximity response assay but weaker in the tube assay, suggesting that its repellency may depend on short-range exposure or a restricted concentration range. In contrast, thyme was slower and more variable in the close-proximity response assay but more effective in the tube assay, suggesting that its active constituents may need to accumulate before reaching a behaviorally effective concentration. These differences underscore the importance of distinguishing rapid spatial repellency from repellency that emerges only after odor buildup or prolonged exposure.

Given the behavioral results, which essential oils might represent the most potent repellent odors to *Anopheles* mosquitoes? There can be many ways to address this question, but when considering essential oils that worked rapidly and consistently (as assayed by the CPA), were long lasting (as assayed by the tube assay), and reduced human attraction (as assayed by the HIC), the essential oils that stood out are lemongrass, peppermint, basil, catnip, spearmint, litsea, lemon eucalyptus, lavender, citronella, cinnamon, rosemary, palmarosa, and thyme (**Figure S2**). The calcium imaging results also suggested these potent essential oils might have shared olfactory receptor targets to mediate their effects.

Repellent testing has traditionally relied on arm-in-cage assays, which measure protection from landing or biting after a product is applied to human skin^34,35^. Although this assay provides an important measure of topical protection, it is not well suited to distinguishing among modes of repellent action because it measures landings and bites by many mosquitoes in a confined space, without differentiating spatial repellency from contact-mediated effects, reduced attraction, or chemical masking^38^. A recent video-tracking study of mosquito movement in the arm-in-cage assay showed that mosquitoes contacted arms treated with repellents such as DEET, picaridin, and PMD before being repelled^36^, supporting the idea that this traditional method can bias results toward contact-mediated repellency. Assays that isolate odor-mediated behavior are therefore needed to identify repellents that act before contact occurs.

Our calcium imaging results suggest that many essential oils act through the mosquito olfactory system. Non-repellent oils in the CPA and tube assay, such as amyris, patchouli and cedar, evoke responses in very few antennal neurons. Meanwhile, several potent oils activated overlapping sets of Orco-positive neurons. These results are consistent with a model in which plant-derived volatile repellents drive avoidance by activating specific olfactory pathways^16,39^. However, the relationship between total antennal activity and behavior was not absolute. Clove, for example, strongly activated many neurons but produced weak repellency in behavioral assays. This suggests that repellency does not simply scale with the number of activated neurons. Instead, avoidance may depend on which neurons are activated, whether attractive channels are also recruited, or how activity is distributed across the antennal population.

The identification of candidate repellency-associated neurons provides a starting point for defining the olfactory circuits that drive mosquito avoidance. These neurons may express receptors tuned to active constituents of the most potent oils. Identifying these receptors could enable targeted screens for new spatial repellents with improved volatility, longevity, human acceptability, and safety. A limitation of the calcium imaging approach in this study is that it measures activity only in Orco-positive olfactory receptor neurons. Other chemosensory pathways, including ionotropic receptor neurons or gustatory receptor neurons, may also contribute to essential oil detection and avoidance^15,18^. Future studies that image or manipulate these additional sensory populations will be needed to determine their roles in spatial repellency.

Chemical composition analysis suggested that the most potent essential oils were enriched for monoterpenes and monoterpenoids. These smaller compounds are generally more volatile than sesquiterpenes and sesquiterpenoids, which may allow them to reach the mosquito antenna more rapidly and at higher airborne concentrations^41^. This could explain why monoterpene-rich oils often acted quickly in the close-proximity response assay. However, volatility alone is unlikely to fully explain repellency, because oils with strong odor emission may still differ in the olfactory neurons they activate and the behaviors they evoke. Thus, effective spatial repellency likely depends on both physicochemical properties and olfactory receptor-level tuning.

The identification of potent active ingredients based on tested odors could lead to improved repellent mixtures^42,43^. However, it is time-consuming and laborious to test hundreds of potential essential oils and chemicals for their odor repellency. We used the behavioral results from the 20 essential oils to generate predictions for untested essential oils. These predictions sufficiently identified essential oils that were highly repellent as they contained abundant levels of constituents found in validated highly repellent essential oils. However, the behavioral predictions were less reliable for identifying weak or non-repellent essential oils. This is likely because repellency predictions were calculated based on the presence of specific chemical subclasses in the repellent essential oils. Essential oils that were repellent when they were predicted to be non-repellent may be due to the presence of untested constituent(s). Overall, the predicted repellency index using chemical composition similarity shows a correlation with observed repellency index. This finding suggests a strategy that can be used to rapidly screen for new active repellent ingredients. Focusing on essential oils with unique compositions that are predicted to have low repellency could help to rapidly identify essential oils that defy prediction, thus identifying previously unidentified active ingredients.

Developing plant-derived spatial repellents will require identifying which essential oil constituents are active, how they interact in mixtures, and how long they remain effective under field-relevant conditions. Essential oils can be highly volatile, which may produce strong short-term repellency but limited duration. Conversely, less volatile compounds may persist longer but fail to reach behaviorally effective airborne concentrations quickly^41,44^. Optimized mixtures may therefore need to balance volatility, potency, and longevity. Formulation strategies that slow evaporation, such as controlled-release devices or fixatives, could extend the effective duration of essential oil–based spatial repellents.

Investigating the mode of action of different repellent products could also help guide the design of improved repellents or repellent mixtures. An ideal product might combine rapid spatial repellency with long-lasting contact protection, while remaining safe for humans, minimally damaging to materials, acceptable in human odor perception, and effective across multiple pest arthropods^39^. Achieving this goal will require standardized assays that separately quantify spatial repellency, contact repellency, reduced attraction, and masking.

Laboratory assays provide a controlled framework for identifying candidate repellents, but field testing will be necessary to evaluate performance under variable temperature, humidity, airflow, skin chemistry, and environmental conditions.

## Conclusions

Essential oils vary widely in their ability to repel *Anopheles* mosquitoes, and their performance depends on behavioral context. Fast-acting repellents in the close-proximity response assay were not always the strongest repellents in the tube or hand-in-cage assays, indicating that spatial repellency, odor accumulation, and host-associated effects can be partially separable. Potent essential oils generally activated antennal odorant receptor neurons, suggesting that olfactory pathways contribute to their repellent effects. However, total neuronal activation did not fully predict behavior, indicating that specific neuronal subsets may encode repellent valence. The most effective oils were enriched in volatile monoterpenes and monoterpenoids, highlighting these compounds as promising candidates for future repellent development. Similarity in chemical composition among essential oils can also predict the repellency of untested oils. Together, these results provide a framework for identifying plant-derived spatial repellents that could complement existing malaria vector control strategies.

## ACKNOWLEDGMENTS

We thank the Johns Hopkins Malaria Research Institute for providing *Anopheles gambiae* KEELE strain mosquitoes. This work was supported by grants from the National Institutes of Health to CJP (NIAID R01Al137078), a JHMRI Predoctoral Fellowship to MNN, and a Special Project Grant from the Johns Hopkins Malaria Research Institute to CJP. We thank the Johns Hopkins Malaria Research Institute and Bloomberg Philanthropies for their support.

## AUTHOR CONTRIBUTIONS

Conceptualization: MNN. and CJP; Methodology: MNN, CJM, HAL, and CJP; Formal Analysis and Investigation: MNN, CJM, and HAL; Writing, Original Draft: MNN, CJM, CJP; Writing, Review & Editing: MNN, CJM, HAL, and CJP; Visualization: MNN and CJM; Supervision and Funding Acquisition: CJP.

## Materials and methods

### Mosquito rearing

*Anopheles coluzzii* (*Orco-QF2, QUAS-GCaMP6s*) and *Anopheles gambiae* (Keele strain) were reared in a chamber maintained at 26 to 28 C, 70 to 80% relative humidity, and a 14:10 light:dark cycle. Eggs were submerged in reverse osmosis (RO) water in a pan, and larvae were fed fish food (TetraMin) daily (approximately 150 larvae per pan). After emergence, adults were transferred into a cage containing a 10% sugar solution. All experiments used unblood-fed, freely mated female mosquitoes aged 6 to 10 days old.

### Behavior assays

All behavioral assays were performed 1 to 5 h before lights-off, at 24 C and 22% relative humidity.

*Hand-in-cage assay* (Figure 1A): Thirty female mosquitoes were transferred into a testing cage (size 20 cm x 20 cm x 20 cm) and allowed to habituate for 15 min before experiments. A human hand wearing a glove was presented behind a netted window that allowed host cues to pass through but prevented mosquitoes from contacting or biting the skin. The same human hand was used for all experiments. Test odors were dissolved in acetone to 10% v/v and applied to the netting above the hand. A set of two nets and a magnetic frame were fixed on the exposed window to prevent mosquitoes from landing directly on treated skin. For each cage, the solvent control was tested before the test odor was applied. We proceeded with the test odor only if more than two mosquitoes landed simultaneously in each minute. The assay was recorded by video for 5 min.

Mosquito landings on the netted window were counted from video recordings. Percent repellency was calculated as: PR = [1 − (landing numbers during treatment / landing numbers during control)] × 100, where landing numbers were counted as the sum of the highest number of mosquitoes landed simultaneously in each minute. One-sample t-tests were used to determine whether percent repellency differed from 0.

*Close-proximity response assay* (Figure 2A): Female mosquitoes were tested individually. A mosquito was transferred by aspirator from a rearing cage into a small mesh-sided testing cage and allowed to rest on one of the cage walls for 3 min. The mosquito was then approached with the larger opening of a 1000 µl pipette tip containing filter paper treated with 10 µl of test odor (at 10% v/v) or mineral oil control. The odor source was held outside the mesh and did not contact the mosquito. The mosquito was observed for 30 s, and the time at which it flew away from the mesh was recorded. Mosquitoes that did not move after 30 s of solvent control exposure were used for subsequent test odorants. Each mosquito was given 1–2 min between odor exposures, or until it rested again on the cage mesh for at least 30 s. Each mosquito was tested with up to four odorants, and odor presentation order was randomized. Kaplan–Meier survival estimates were used to analyze the proportion of mosquitoes remaining on the mesh over time. Log-rank test was used to compare all oils’ time to repel against solvent control. Analyses were performed in Python using standard libraries and external packages including pandas, Matplotlib, and scikit-survival. In subsequent analysis, the repellency index was calculated as: RI = (30 – time to repel)/30*100, averaged across 30 animals. In chemical composition analysis, the repellency index was determined as the percentage of mosquitoes repelled by each odor after 5 seconds.

*Tube repellency assay* (Figure 3): Groups of 6–8 female mosquitoes were transferred into prepared glass tubes. Tubes were enclosed on both ends with nylon mesh and covered with clear conical polypropylene caps.

Mosquitoes were allowed to acclimate for 15 min before odor presentation. Filter paper treated with 10 µl of test odor (at 1% v/v) or mineral oil control was placed inside one cap, outside the direct reach of mosquito appendages. Mosquito distribution was recorded for 30 minutes.

The repellency index was calculated as:

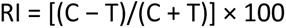

where C is the number of mosquitoes in the control half of the tube, farthest from the treated filter paper, and T is the number of mosquitoes in the treatment half, closest to the treated filter paper. Positive RI values indicate avoidance of the treated side. At later time points, some mosquitoes became immobilized or knocked down by certain odors. Only mosquitoes that were able to stand on their legs were included in RI calculations.

One-sample tests were used to compare RI values against a null expectation of 0 at selected time points. Where RI was analyzed across multiple time points, repeated-measures models were used to account for within-trial correlations over time. The tube assay provides a controlled semi-enclosed environment for measuring spatial avoidance but may not fully reflect airflow and dilution conditions in natural settings.

### Calcium imaging assay

Mosquito preparation: Female transgenic *Anopheles coluzzii* mosquitoes expressing GCaMP6s in Orco-positive olfactory receptor neurons were immobilized on ice for 1 min. Wings and legs were removed with fine forceps. Each mosquito was placed laterally on double-sided tape mounted on a glass slide, with the body and one eye attached to the tape. The antennae and maxillary palps were positioned and stabilized with pulled glass capillary tips. All recordings were performed from the 11th antennal segment.

*Imaging system:* Calcium imaging was performed using a 50× objective mounted on a Zeiss Axio Examiner D1 microscope. A Zeiss Illuminator HXP 200C light source and an eGFP filter cube were used for fluorescence excitation and detection. Videos were recorded with an EMCCD camera using Andor Solis software. Recordings lasted 20 s at 512 × 512 pixel resolution with a 200 ms exposure time, corresponding to 5 Hz acquisition.

*Odorant preparation and delivery:* For liquid products, 10 µl of odorant diluted in mineral oil at 1% v/v was applied to filter paper and placed inside a Pasteur pipette connected to a 1000 µl pipette tip. For products in other formats, filter paper was saturated with the product. The Pasteur pipette was inserted into a plastic serological pipette carrying a continuous stream of purified air directed toward the antenna. A stimulus controller was used to divert a 1 s pulse of filtered air through the odor pipette approximately 10 s after the start of each recording. Odor presentation order was randomized, and new odor pipettes were prepared for each recording session. Each animal was tested with all selected odors and mineral oil control.

#### Analysis of calcium imaging recordings

Responses from each animal were concatenated into a single image stack. Fiji was used to stabilize recordings and correct for motion using the Image Stabilizer plugin. Regions of interest were selected based on fluorescence intensity and odor-evoked responses. Raw fluorescence values were extracted for each region of interest, and ΔF/F values were calculated using custom Python scripts:

ΔF/F = (F − F₀)/F₀, where F₀ was defined as the average fluorescence during the 20 frames preceding odor stimulation. Peak ΔF/F values following odor onset were used for response quantification.

Jaccard similarity was used to see how much the odors overlap with each other in their activation pattern. Population-level responses were analyzed using principal component analysis for each animal. All cells from all animals were then analyzed using Ward hierarchical clustering on their z-scored response profile, and Uniform Manifold Approximation and Projection was used to visualize their activities in 2D.

### Chemical composition analysis

Chemical composition data and % abundance for each essential oil were obtained from manufacturer-provided GC-MS reports. Constituents were classified by chemical class; terpenoids were sub-classified by their (i) oxygenation status, i.e. terpene, or terpenoid, (ii) carbon skeleton, i.e. mono- or sesqui- and (iii) ring structure, i.e. acyclic, monocyclic, bicyclic, and tricyclic. No other sub-classes of terpenoids were significantly present in any of the oils tested, i.e. tetracyclic ring structures or diterpenoids. The combination of these factors created 14 distinct sub-classes that encapsulated all constituents present in our oils: Acyclic Monoterpene, Acyclic Monoterpenoid, Acyclic Sesquiterpene, Acyclic Sesquiterpenoid, Monocyclic Monoterpene, Monocyclic Monoterpenoid, Monocyclic Sesquiterpene, Monocyclic Sesquiterpenoid, Bicyclic Monoterpene, Bicyclic Monoterpenoid, Bicyclic Sesquiterpene, Bicyclic Sesquiterpenoid, Tricyclic Sesquiterpene, Tricyclic Sesquiterpenoid. The relative abundance of each sub-class was then calculated for each oil as total percent relative to all terpenoids present. Correlation coefficients were then generated using the relative terpenoid abundance values for each sub-factor (oxygenation status, carbon skeleton, carbocyclic structure) and the aggregate repellency for each oil. Aggregate repellency was the average repellency value of the close-proximity assay, tube assay, and hand-in-cage assay. Simple linear regression analysis was used to determine the extent that repellency could be predicted by the molecular characteristics of the composite terpenoids present in each oil.

### Predicting and ranking of untested essential oils’ repellency

GC-MS relative abundance profiles were collected from four commercial brands (Plant Therapy, Edens Garden, Rocky Mountain Oils, Revive EO) for 160 commercial essential oil types drawn from 1,385 individual commercial lots. Co-eluting peaks were excluded and each GC-MS dataset was renormalized to 100%. A single representative profile for each essential oil was generated by taking the median across all lots and brands. All ingredient names were changed to canonical forms. For each untested oil, the relative abundance of each sub-class was calculated in a similar way as the tested oils. Then, we used cosine similarity to compare each untested oils’ composition to 20 tested oils. The predicted repellency index for each untested oil was defined as the sum of its similarities to the tested oils, weighted by their repellency.

### AI-assisted classification of chemical class based on PubChem, with human verification

Claude Opus 4.8 (Anthropic) and ChatGPT 5.5 (OpenAI) were used with completed drafts to assist with improving clarity, grammar, and organization during manuscript preparation. Claude Opus 4.8 was used to reorganize GC-MS data from all companies, with human verification. No AI tools were used to generate data, perform analyses, or draw scientific conclusions. All AI-assisted text was fully reviewed, edited, and verified by the authors, who take full responsibility for the content of this article.

## Supplementary Information

**Supplementary Figure 1.**
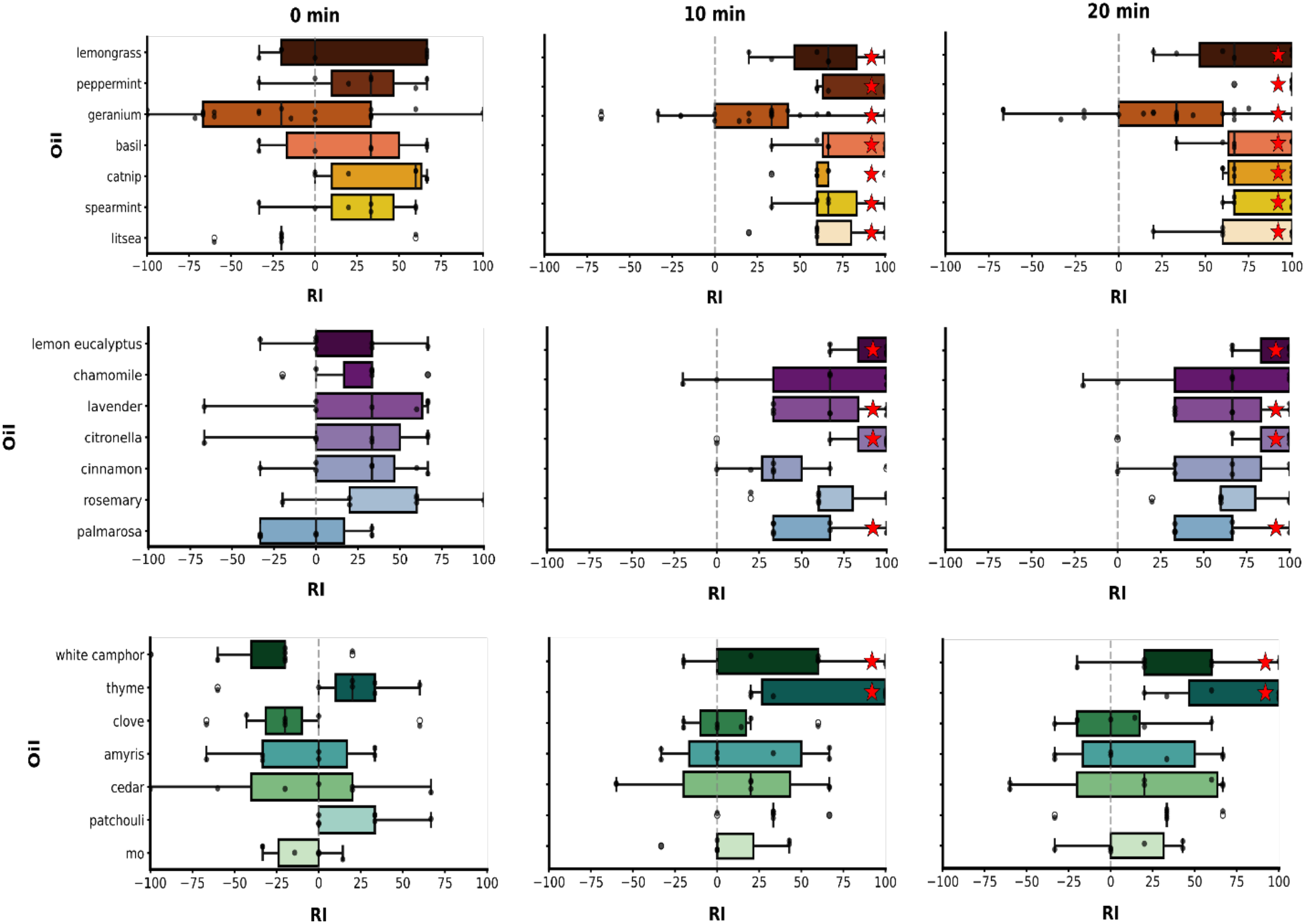
Repellency indices (RI) in the tube assay for high-, intermediate-, and low-potency oils as defined by the close-proximity response assay. Red asterisks indicate RI values at 30 minutes significantly different from 0 minutes (p < 0.05). Statistical analysis was performed using Wilcoxon signed-rank test, n = 7 trials per odor, with 6 mosquitoes per trial.

**Supplementary Figure 2.**
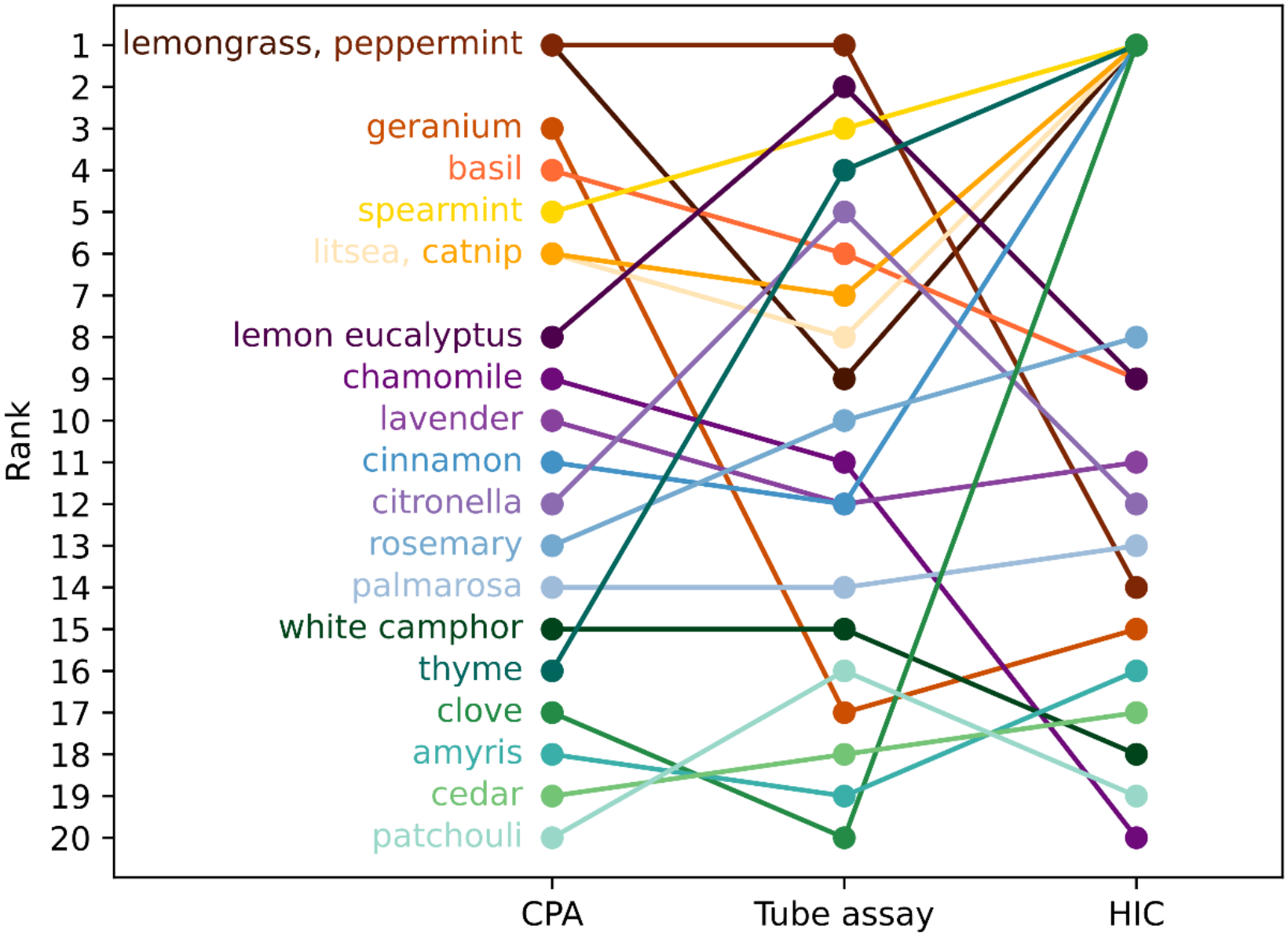
Relative ranking of 20 oils across three assays based on their average RIs in each assay.

**Supplementary Figure 3.**
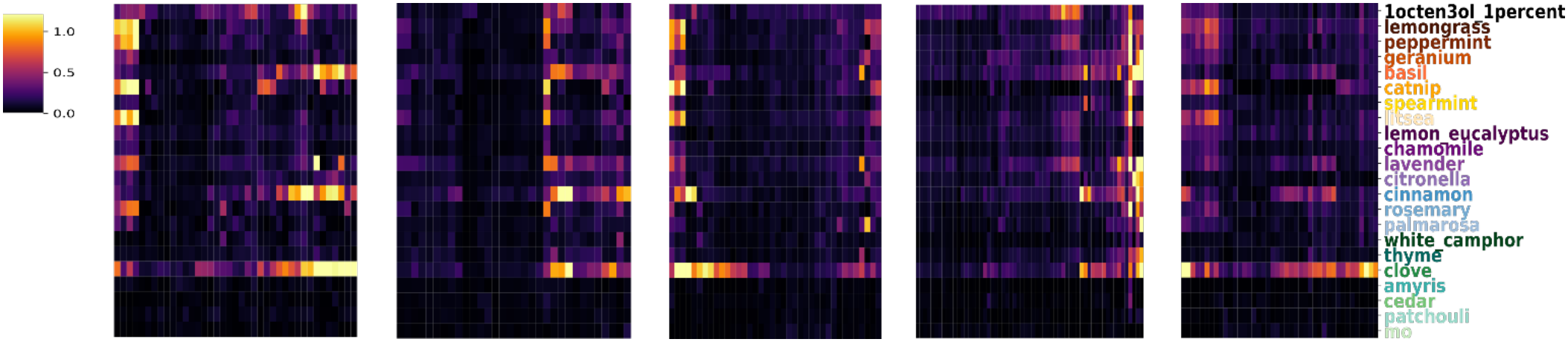
Heatmap of antennal neuron responses in 5 animals to 20 essential oils, 1-octen-3-ol, and solvent control. Rows indicate odor stimuli and columns indicate regions of interest corresponding to responding neurons. Color indicates peak ΔF/F response amplitude standardized for each ROI.

**Supplementary Figure 4.**
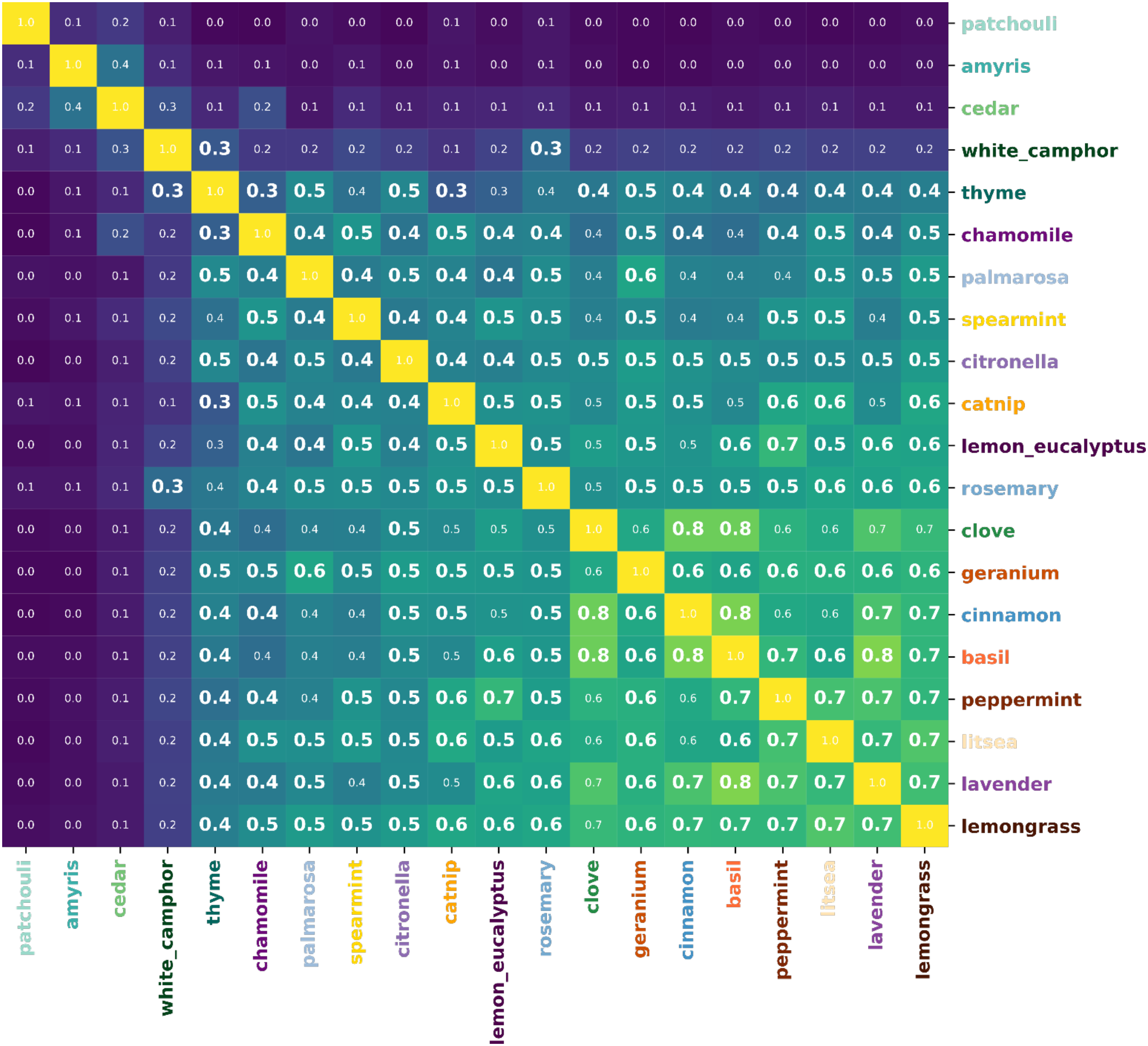
Jaccard similarity for odor pairs. Larger values indicate similarity significantly greater than expected by chance.

**Supplementary Figure 5.**
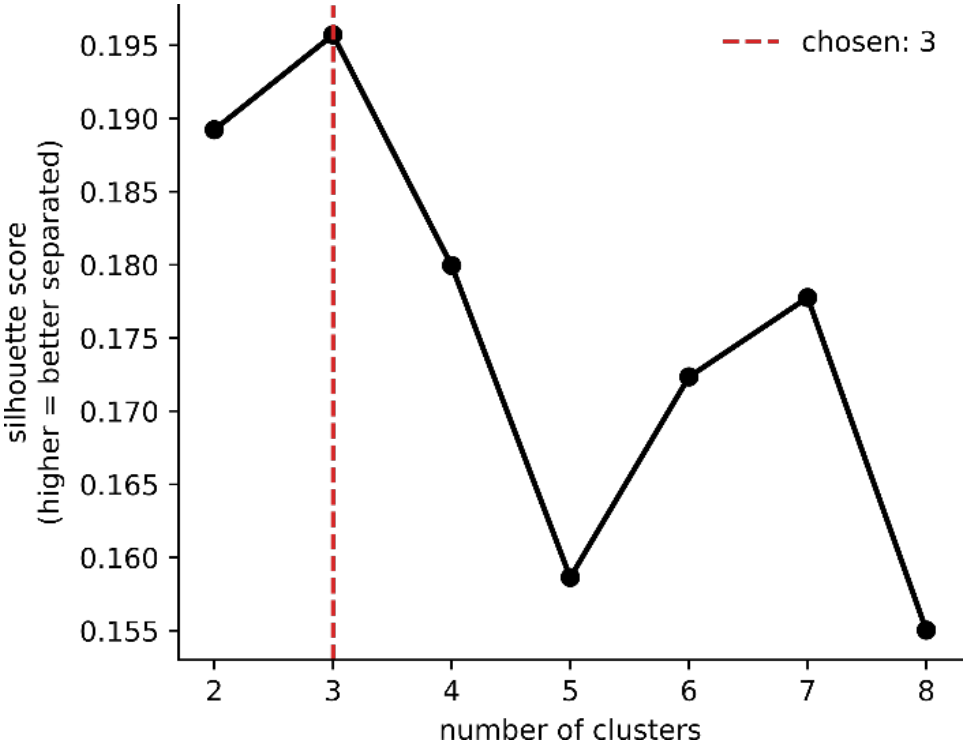
The number of clusters were evaluated using the silhouette score.

**Supplementary Figure 6.**
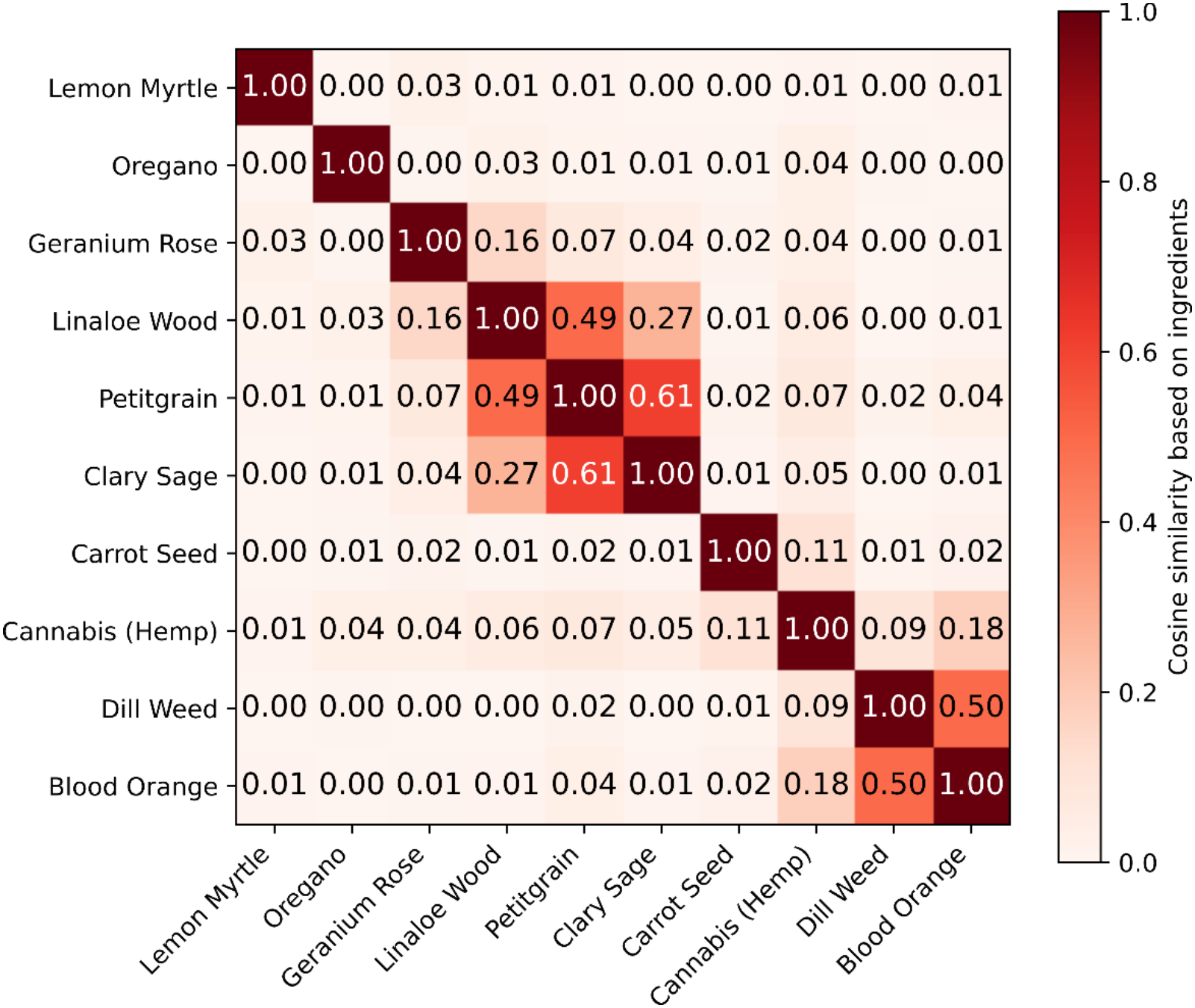
Cosine similarity between validation oils based on their ingredients.

## REFERENCES

1. Ntoumi, F. et al. Malaria resurgence in Africa: confronting the challenges. Lancet Infect. Dis. 25, 1066–1068 (2025).

2. World Health Organization. World malaria report 2025: Addressing the threat of antimalarial drug resistance. (2025).

3. Bhatt, S. et al. The effect of malaria control on Plasmodium falciparum in Africa between 2000 and 2015. Nature 526, 207–211 (2015).

4. Pryce, J., Medley, N. & Choi, L. Indoor residual spraying for preventing malaria in communities using insecticide-treated nets - Pryce, J - 2022 | Cochrane Library. https://www.cochranelibrary.com/cdsr/doi/10.1002/14651858.CD012688.pub3/full.

5. Syme, T. et al. Which indoor residual spraying insecticide best complements standard pyrethroid long-lasting insecticidal nets for improved control of pyrethroid resistant malaria vectors? PLOS ONE 16, e0245804 (2021).

6. Donnelly, M. J., Kamau, A., McDermott, D., Nagi, S. C. & Summers, S. Polygenic scores for genomic surveillance of insecticide resistance in malaria control. Trends Parasitol. 42, 454–462 (2026).

7. Ranson, H. et al. Pyrethroid resistance in African anopheline mosquitoes: what are the implications for malaria control? Trends Parasitol. 27, 91–98 (2011).

8. Ochomo, E. O. et al. Effect of a spatial repellent on malaria incidence in an area of western Kenya characterised by high malaria transmission, insecticide resistance, and universal coverage of insecticide treated nets (part of the AEGIS Consortium): a cluster-randomised, controlled trial. The Lancet 405, 147–156 (2025).

9. Protopopoff, N. et al. Effectiveness of a long-lasting piperonyl butoxide-treated insecticidal net and indoor residual spray interventions, separately and together, against malaria transmitted by pyrethroid-resistant mosquitoes: a cluster, randomised controlled, two-by-two factorial design trial. The Lancet 391, 1577–1588 (2018).

10. Meier, C. J., Nguyen, M. N. & Potter, C. J. Making scents of mosquito repellents. Trends Parasitol. 41, 280–289 (2025).

11. Achee, N. L. et al. Spatial repellents: from discovery and development to evidence-based validation. Malar. J. 11, 164 (2012).

12. Afify, A. & Potter, C. J. Insect repellents mediate species-specific olfactory behaviours in mosquitoes. Malar. J. 19, 127 (2020).

13. Stevenson, J. C. et al. Controlled release spatial repellent devices (CRDs) as novel tools against malaria transmission: a semi-field study in Macha, Zambia. Malar. J. 17, 437 (2018).

14. Liu, F. et al. A dual-target molecular mechanism of pyrethrum repellency against mosquitoes. Nat. Commun. 12, 2553 (2021).

15. Valbon, W. et al. Bioallethrin activates specific olfactory sensory neurons and elicits spatial repellency in Aedes aegypti. Pest Manag. Sci. 78, 438–445 (2022).

16. Afify, A., Betz, J. F., Riabinina, O., Lahondère, C. & Potter, C. J. Commonly Used Insect Repellents Hide Human Odors from Anopheles Mosquitoes. Curr. Biol. 29, 3669–3680.e5 (2019).

17. Lee, Y., Kim, S. H. & Montell, C. Avoiding DEET through Insect Gustatory Receptors. Neuron 67, 555–561 (2010).

18. Sanford, J. L., Shields, V. D. C. & Dickens, J. C. Gustatory receptor neuron responds to DEET and other insect repellents in the yellow-fever mosquito, Aedes aegypti. Naturwissenschaften 100, 269–273 (2013).

19. DeGennaro, M. et al. orco mutant mosquitoes lose strong preference for humans and are not repelled by volatile DEET. Nature 498, 487–491 (2013).

20. Dennis, E. J., Goldman, O. V. & Vosshall, L. B. *Aedes aegypti* Mosquitoes Use Their Legs to Sense DEET on Contact. Curr. Biol. 29, 1551–1556.e5 (2019).

21. Chen, I. et al. Volatile pyrethroid spatial repellents for preventing mosquito bites: a systematic review and meta-analysis. eBioMedicine 119, (2025).

22. Okeyo, S. et al. Molecular markers of reduced behavioral sensitivity to transfluthrin in Anopheles gambiae s.s. from Western Kenya. BMC Genomics 26, 565 (2025).

23. Andreazza, F., et al. Sodium channel activation underlies transfluthrin repellency in Aedes aegypti. PLoS Negl. Trop. Dis. 15, e0009546 (2021).

24. Yang, L. et al. Reduced effectiveness of repellents in a pyrethroid-resistant strain of Aedes aegypti (Diptera: culicidae) and its correlation with olfactory sensitivity. Pest Manag. Sci. 76, 118–124 (2020).

25. Liu, F. et al. A dual-target molecular mechanism of pyrethrum repellency against mosquitoes. Nat. Commun. 12, 2553 (2021).

26. Andreazza, F., Valbon, W. & Dong, K. Transfluthrin enhances odorant receptor-mediated spatial repellency in *Aedes aegypti*. Pestic. Biochem. Physiol. 192, 105387 (2023).

27. Asadollahi, A., Khoobdel, M., Zahraei-Ramazani, A., Azarmi, S. & Mosawi, S. H. Effectiveness of plant-based repellents against different Anopheles species: a systematic review. Malar. J. 18, 436 (2019).

28. Amer, A. & Mehlhorn, H. Repellency effect of forty-one essential oils against Aedes, Anopheles, and Culex mosquitoes. Parasitol. Res. 99, 478–490 (2006).

29. Luker, H. A. et al. Repellent efficacy of 20 essential oils on Aedes aegypti mosquitoes and Ixodes scapularis ticks in contact-repellency assays. Sci. Rep. 13, 1705 (2023).

30. Essential Oil Composition and Spatial Repellency against Aedes aegypti Using a High-Throughput Screening System. 46711–46722 (2026) doi:10.1021/acsomega.6c04497.

31. Trongtokit, Y., Rongsriyam, Y., Komalamisra, N. & Apiwathnasorn, C. Comparative repellency of 38 essential oils against mosquito bites. Phytother. Res. 19, 303–309 (2005).

32. Azad, S. Analysis on the Antimicrobial and Repellent Activities of Cymbopogon martinii Essential Oil. Biosci. Biotechnol. Res. Commun. 14, 905–915 (2021).

33. Maia, M. F. & Moore, S. J. Plant-based insect repellents: a review of their efficacy, development and testing. Malar. J. 10, S11 (2011).

34. World Health Organization. Guidelines For Efficacy Testing Of Mosquito Repellents For Human Skin. (2009).

35. United States Environmental Protection Agency. Product Performance Test Guidelines OPPTS 810.3700 Insect Repellents to be Applied to Human Skin. (2010).

36. Fatou, M. & Müller, P. In the arm-in-cage test, topical repellents activate mosquitoes to disengage upon contact instead of repelling them at distance. Sci. Rep. 14, 24745 (2024).

37. Moreno-Gómez, M. et al. Two New Alternatives to the Conventional Arm-in-Cage Test for Assessing Topical Repellents. J. Med. Entomol. 58, 1826–1838 (2021).

38. Luker, H. A. A critical review of current laboratory methods used to evaluate mosquito repellents. *Front*. Insect Sci. 4, (2024).

39. Nguyen, M. N., Johnson, J. M., Olaleye, I. & Potter, C. J. Odor repellency and neuronal responses of commercial products towards Anopheles mosquitoes. Malar. J. 25, 42 (2025).

40. Ludwiczuk, A., Skalicka-Woźniak, K. & Georgiev, M. I. Chapter 11 - Terpenoids. in Pharmacognosy (eds Badal, S. & Delgoda, R.) 233–266 (Academic Press, Boston, 2017). doi:10.1016/B978-0-12-802104-0.00011-1.

41. Norris, E. J. & Coats, J. R. Current and Future Repellent Technologies: The Potential of Spatial Repellents and Their Place in Mosquito-Borne Disease Control. Int. J. Environ. Res. Public. Health 14, 124 (2017).

42. Wei, J. N. et al. A deep learning and digital archaeology approach for mosquito repellent discovery. Chem. Senses 50, bjaf021 (2025).

43. Katritzky, A. R. et al. Synthesis and bioassay of improved mosquito repellents predicted from chemical structure. Proc. Natl. Acad. Sci. 105, 7359–7364 (2008).

44. Paluch, G., Grodnitzky, J., Bartholomay, L. & Coats, J. Quantitative Structure−Activity Relationship of Botanical Sesquiterpenes: Spatial and Contact Repellency to the Yellow Fever Mosquito, Aedes aegypti. J. Agric. Food Chem. 57, 7618–7625 (2009).

